# Surgical lymphatic manipulation for modulation of orbital immunity

**DOI:** 10.64898/2026.12.11.772206

**Authors:** Michelle M Maeng, Eric Song

## Abstract

**Purpose:** We defined the lymph nodes that drain the murine orbit, characterized their immune profiles, and tested whether selective interruption of drainage alters orbital immunity.

**Methods:** In this experimental study, fluorescent dextran and Evans blue were injected into five ocular and orbital compartments of C57BL/6 mice, and dye in the parotid, superficial cervical, and deep cervical lymph nodes was measured. Dye retention was quantified after ligation of the afferent lymphatics of individual lymph nodes. CD4 T cell profiles of the nodes draining the retrobulbar space were assessed by flow cytometry. Nodes were ligated before retrobulbar implantation of YUMMER1.7 melanoma cells, and survival after anti-programmed cell death protein 1 treatment and the tumor-infiltrating T cell profile were evaluated.

**Results:** Retrobulbar injections drained ipsilaterally to the parotid, superficial cervical, and deep cervical nodes, whereas intravitreal injections drained bilaterally to the superficial and deep cervical nodes. Ligation prolonged dye retention in a compartment-dependent manner. The parotid and superficial cervical nodes were enriched for T helper 1 cells, and the deep cervical nodes for regulatory T cells. Deep cervical ligation improved survival after anti-programmed cell death protein 1 therapy and increased the tumor-infiltrating T helper 1 to regulatory T cell ratio, whereas parotid or superficial cervical ligation led to earlier endpoints.

**Conclusions:** Orbital lymphatic drainage is regionally segmented, and its draining lymph nodes carry distinct immune programs. Node-specific ligation shifted anti-tumor immunity in a murine model, supporting lymphatic manipulation as a hypothesis-generating approach to orbital disease.

## Introduction

The lymphatic system is a central regulator of both fluid homeostasis and immune surveillance, maintaining interstitial balance while serving as the conduit through which antigens and antigen-presenting cells reach draining lymph nodes (LNs). A ubiquitously present vascular system, it is best known for enabling adaptive immunity through T cell priming and germinal center B cell responses in the LNs. Beyond activation, it also shapes two other immune outcomes: tolerance and suppression.^1^ Tolerance allows the immune system to recognize and accept self-antigens and innocuous exogenous material^2^; when tolerance breaks down, the result can be autoimmune disease, food allergy, or chronic inflammatory pathology. Immune suppression, by contrast, actively downregulates inflammation and tissue damage, a process that malignancies co-opt to promote tumorigenesis.^3^

Growing evidence indicates that lymphatic architecture is functionally specialized, rather than passive, interchangeable sieves.^4^ If so, the direction of lymphatic drainage may shape not only whether an immune response occurs, but what kind. The orbit is a useful test of this idea. It houses tissues prone to malignant as well as inflammatory pathologies, including thyroid eye disease, nonspecific orbital inflammation, lymphoproliferative and other neoplasms. Treatment for non-malignant causes remains largely nonspecific and relies on corticosteroids or broad immunosuppression.^5^

Whether the orbit contains functionally relevant lymphatics at all has been debated for more than half a century. Endothelial-lined channels have been described in animal models and in few human structures, such as the optic nerve sheath and lacrimal gland, but the deep orbit has generally been regarded as alymphatic, and the connection between orbital tissue and its extra-orbital nodal circuitry has not been systemically defined.^6–11^ Any attempt to manipulate orbital drainage therapeutically first requires a blueprint of where the orbit drains and what immunological role each destination node carries.

Herein, we map the LNs that drain the murine orbit, characterize the immune environment of each node, and test whether selective surgical interruption of drainage can steer orbital immune response. Using compartment-specific tracing, immune profiling, and surgical ligation in a retrobulbar cancer model, we show that orbital drainage is regionally segmented, that separate nodes carry pro-inflammatory or tolerogenic profiles, and that ligating a defined node shifts the balance of the response in a predictable direction. These findings support therapeutic or surgical immune modulation as a potential approach to inflammatory, autoimmune, and neoplastic orbital disease.

## Methods

### Animal models

All experiments were conducted in accordance with institutional guidelines for the care and use of animals. Adult C57BL/6 mice were used for all procedures, with sample sizes determined by preliminary power calculations to ensure statistical relevance. The mice were housed in standard conditions and allowed free acc ess to food and water. Sample sizes were n = 10 per compartment for Figure 1, n = 5 per group for Figure 2, n = 4 per group for Figure 3, n = 6 per group for Figure 4, and n = 10 per group for Figure 5. Six- to ten-week-old female mice were used for all study purposes. Prior to any invasive procedures, the mice were anesthetized via intraperitoneal injection of a ketamine (100 mg/kg) and xylazine (10 mg/kg) mixture. All injections for anesthesia and dye were administered using a 30-gauge needle attached to a blunt-ended 10 microliter Hamilton syringe with an infusion rate of 1 microliter min^−1^. The locations of each needle placement are described below.

**Figure 1.**
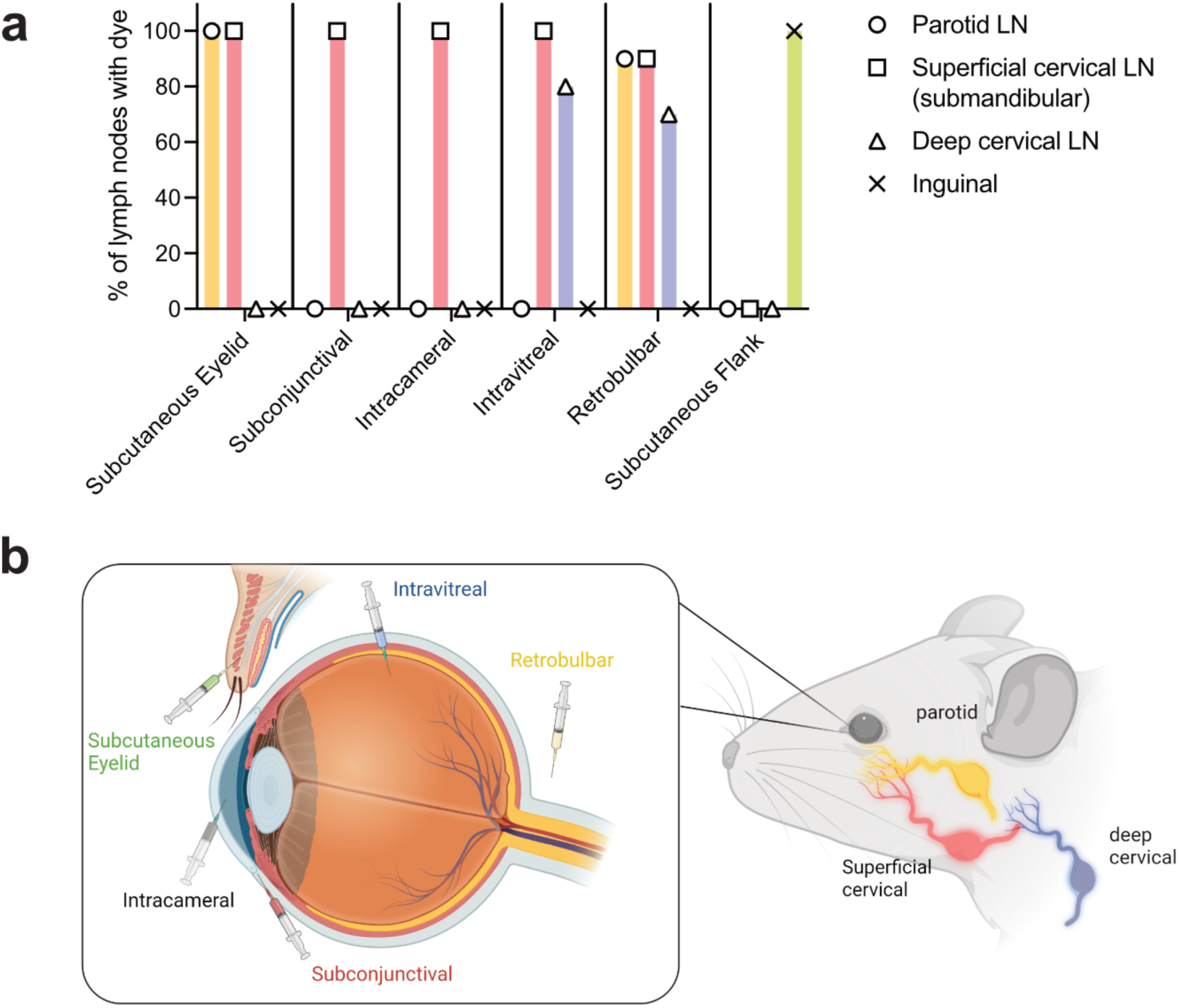
Ocular and orbital compartments drain to distinct sets of regional lymph nodes. **a,** Percentage of lymph nodes (LNs) with detectable dye 12 hours after injection of Evans blue or fluorescent dextran (40 or 70 kDa) into the subcutaneous eyelid, subconjunctival, intracameral, intravitreal, or retrobulbar compartment, or into flank subcutaneous tissue as a control. Symbols indicate LN group: parotid (pLN, circle), superficial cervical (sCLN; square), deep cervical (dCLN, triangle), and inguinal (cross). **b,** Schematic of injection sites and draining LN groups (yellow, pLN; red, sCLN; blue, dCLN).

**Figure 2.**
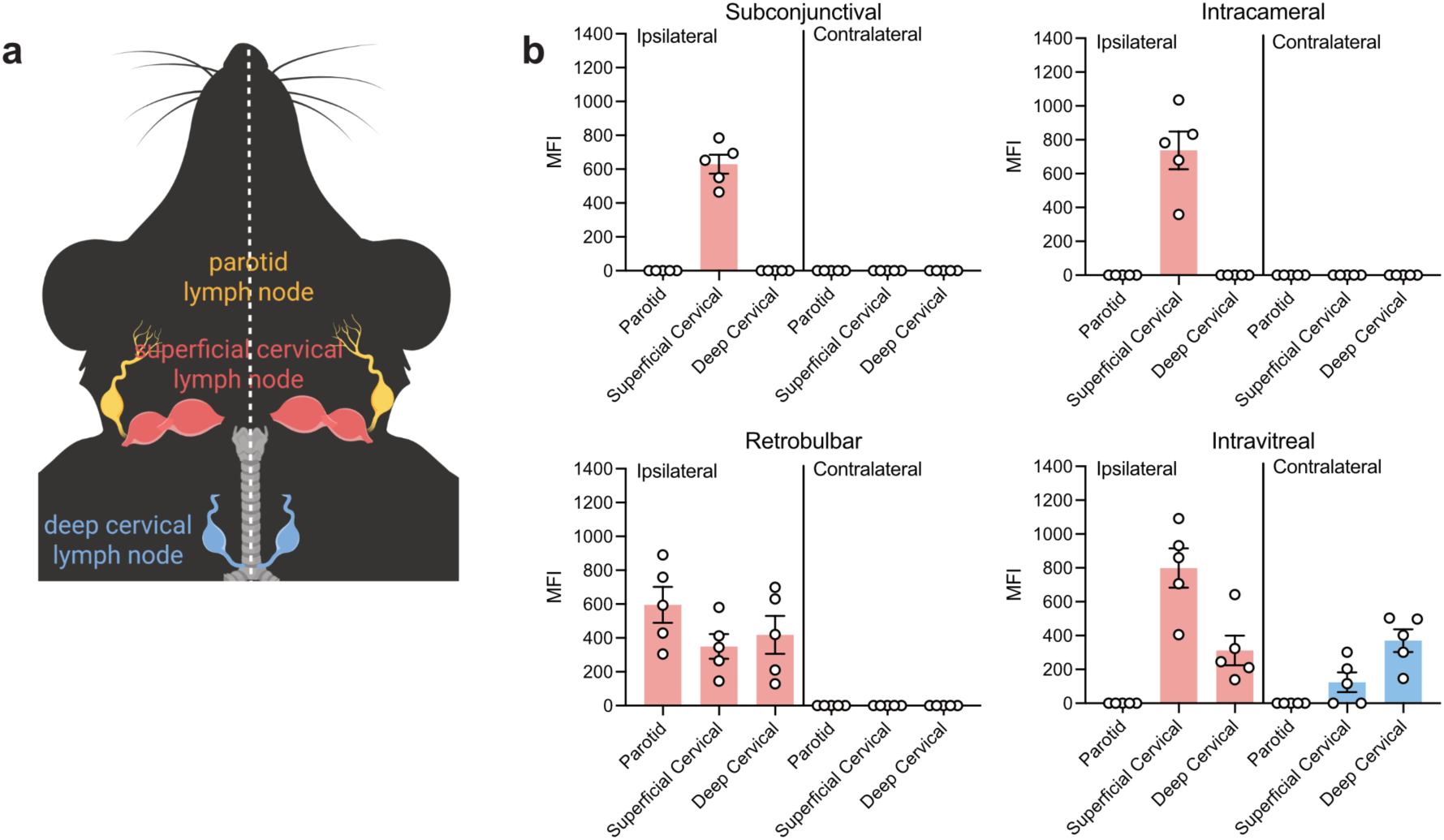
Laterality of ocular and orbital lymphatic drainage. **a,** Schematic of the paired pLNs, sCLNs, and dCLNs. **b,** Dye fluorescence (mean fluorescence intensity, MFI) in ipsilateral (pink) and contralateral (blue) LNs 12 hours after subconjunctival, intracameral, retrobulbar, or intravitreal injection of fluorescent dextran (FITC or TRITC; 40 or 70 kDa). Each point represents one mouse. Bars show mean ± SEM. Values are measured against a baseline of zero, so no statistical comparisons are shown.

**Figure 3.**
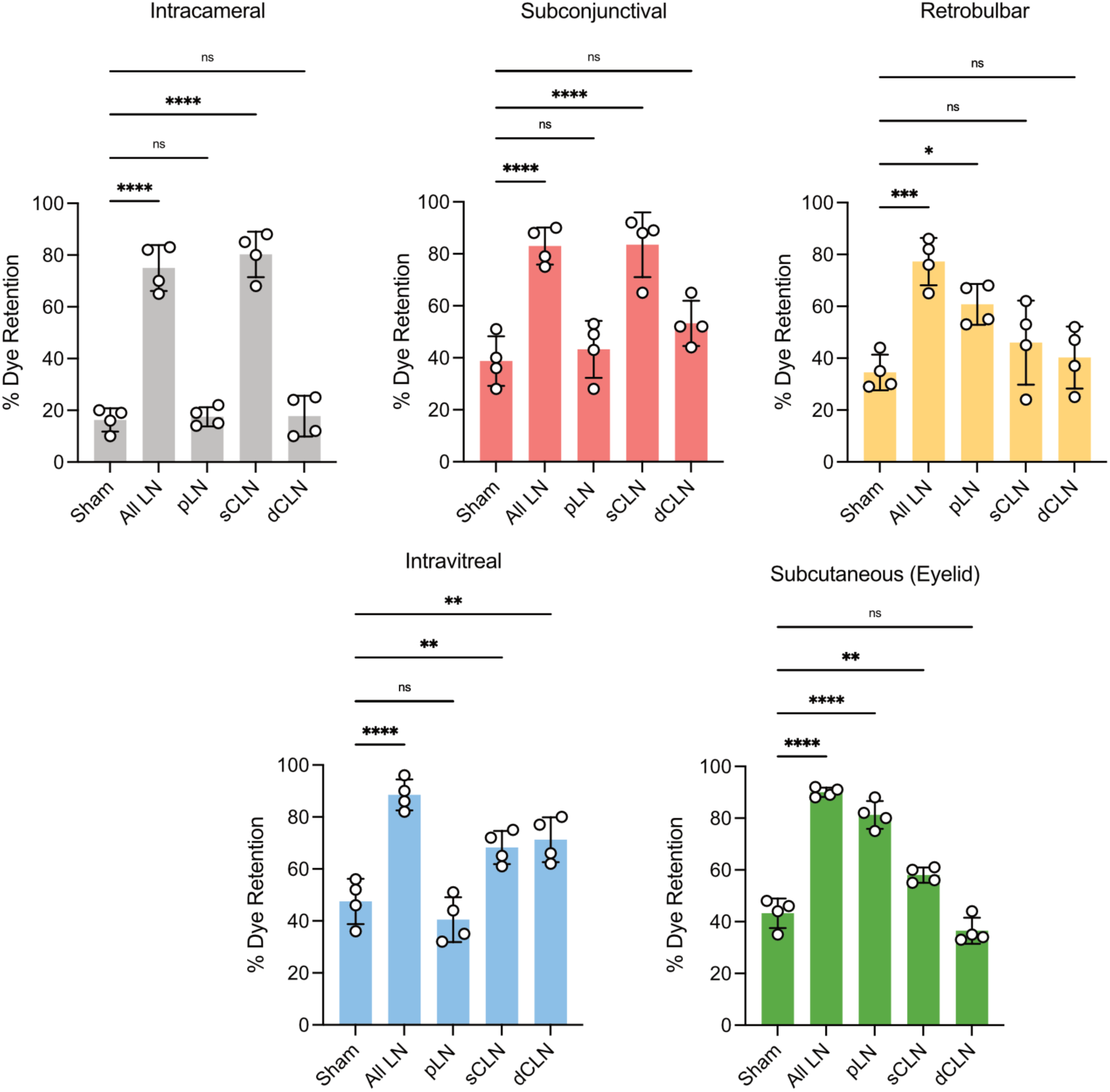
Individual LNs differentially contribute to drainage from each compartment. Percentage of dye retention in the eye (in the eyelid for the eyelid injection) 6 hours after intracameral, subconjunctival, retrobulbar, intravitreal, or subcutaneous eyelid injection. Dye was injected 2 days after sham surgery, ligation of all three LN groups (All LN), or ligation of the pLNs, sCLNs, or dCLNs alone. Bar colors indicate injection route as in Figure 1b. Each point represents one mouse. Bars show mean ± SEM. Comparisons are versus sham; ns, not significant; *P < 0.05, **P < 0.01, ***P < 0.005, ****P < 0.001.

**Figure 4.**
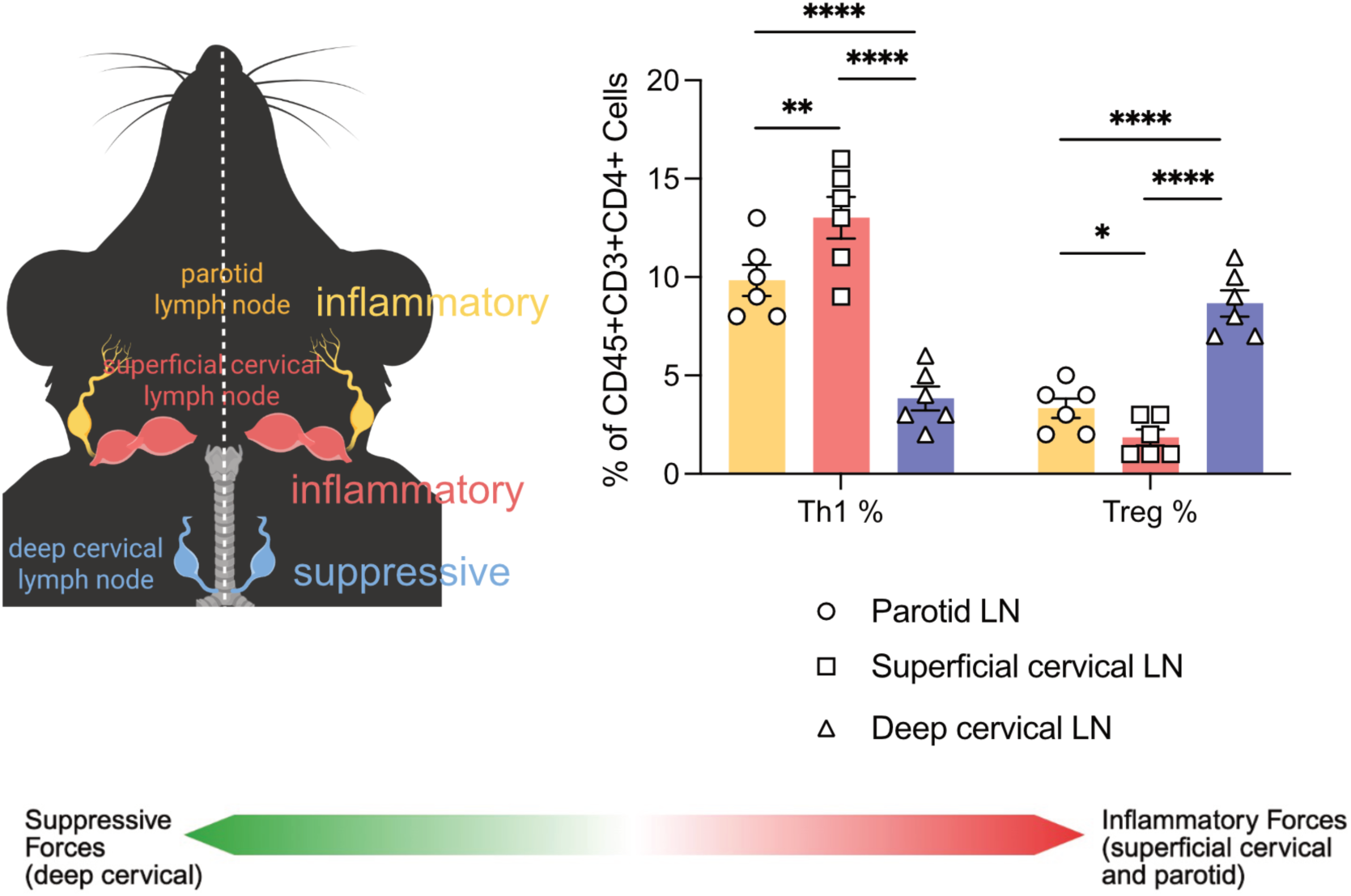
LNs draining the retrobulbar space have distinct T cell profiles. Frequency of T helper 1 (Th1; T-bet⁺) and regulatory T (Treg; FOXP3⁺) cells among CD45⁺CD3⁺CD4⁺ cells in the pLNs, sCLNs, and dCLNs of tumor-free C57BL/6 mice. Each point represents one mouse. Bars show mean ± SEM. *P < 0.05, **P < 0.01, ***P < 0.005, ****P < 0.001. Schematic summarizes the more inflammatory (Th1-high, Treg-low) profile of the pLN and sCLN versus the suppressive (Th1-low, Treg-high) profile of the dCLN.

**Figure 5.**
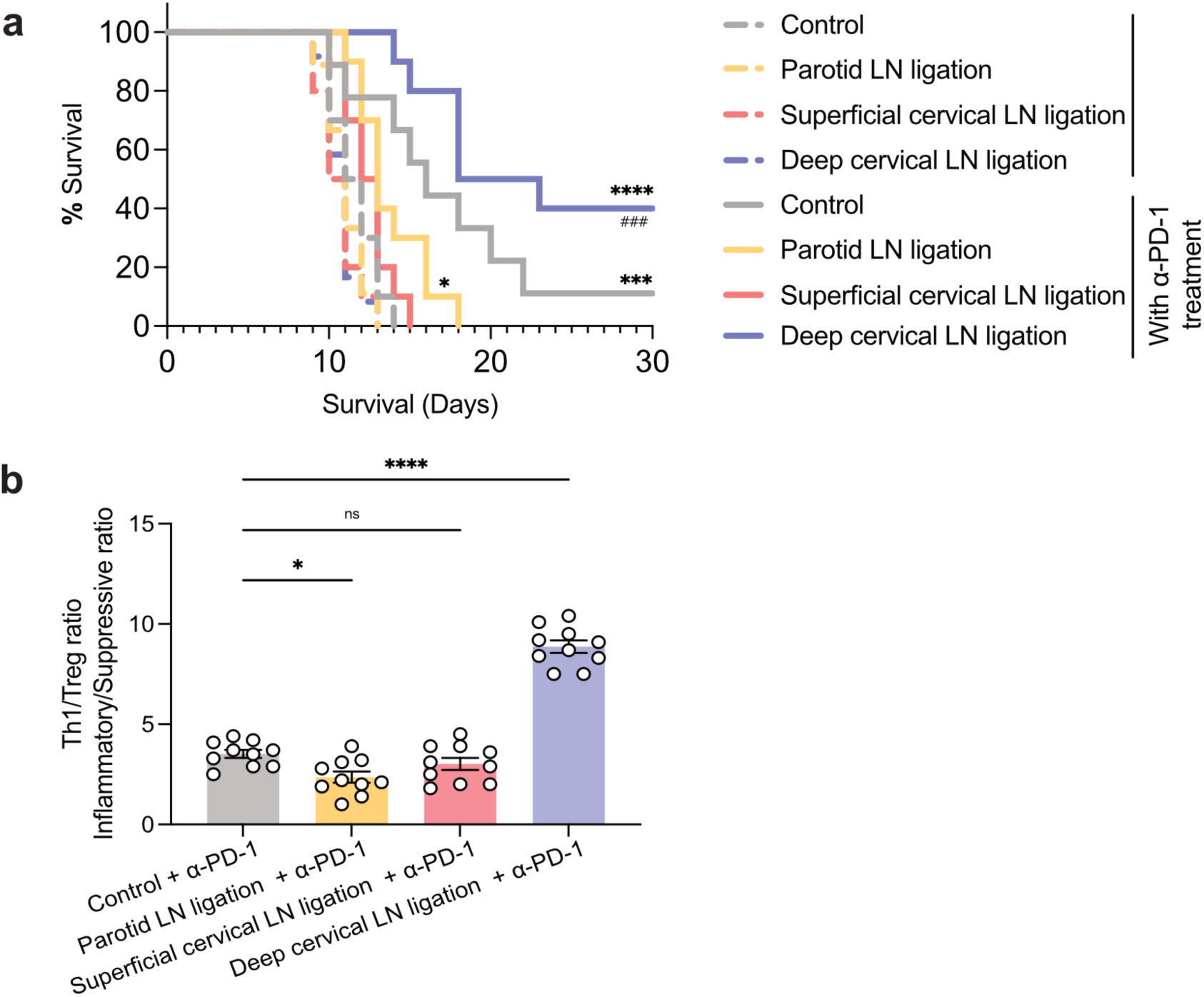
dCLN ligation improves survival after anti-PD-1 therapy and increases the intratumoral Th1/Treg ratio. **a,** Kaplan-Meier survival of mice after retrobulbar implantation of 5 × 10⁴ YUMMER1.7 cells, with pLN, sCLN, or dCLN ligation or sham surgery, treated with anti-PD-1 (solid) or isotype control antibody (dashed) on days 5, 7, and 9. n = 10 per group. Stars indicate log-rank comparisons against the isotype-treated control group (dashed gray); ###P < 0.005 for the comparison of dCLN ligation + anti-PD-1 with control + anti-PD-1 (# symbols follow the same thresholds as *). Log-rank P values were not adjusted for multiple comparisons. **b,** Th1/Treg ratio among tumor-infiltrating CD4⁺ T cells on day 10 after tumor implantation in anti-PD-1-treated mice (n = 10 per group); bars show mean ± SEM. Comparisons are versus control + anti-PD-1; ns, not significant. For both panels: *P < 0.05, **P < 0.01, ***P < 0.005, ****P < 0.001.

### Ocular and orbital injections

Intravitreal injections: First, pupillary dilation was achieved with 1% tropicamide and 5% phenylephrine ophthalmic solution. A 30-gauge 10 microliter Hamilton syringe with a blunt-ended tip was inserted at the limbus and the needle tip was visualized in the vitreous through the dilated pupil.

Intracameral injections were performed 1-2 mm into the anterior chamber from the peripheral cornea. The needle was placed immediately anterior to the limbus, parallel to the iris.

Subconjunctival injections were carried out along the inferior palpebral conjunctiva. Retrobulbar injections were performed in the inferotemporal orbital quadrant in the retrobulbar space.

Eyelid injections were performed in the upper eyelid approximately 2 mm from the upper eyelid margin.

A subcutaneous injection was performed as the positive control in the flank near the inguinal LN.

After each injection, petrolatum ophthalmic ointment was applied on the eye. Mice were placed on heating pads and continuously monitored until full recovery from anesthesia.

### Lymphatic tracing

To quantify mean fluorescence intensity within different compartments of the globe and orbit, dextran conjugated to either fluorescein isothiocyanate (40kDa and 70kDa), tetramethylrhodamine (40kDa and 70kDa), or Evans Blue dye was injected into each respective compartment as described above. To analyze dye drainage kinetics from the eye, the eye was harvested at serial time points and was homogenized in 150 μl PBS using the bead beating method (Lysing Matrix D, 116913500, MP Biomedicals). The homogenized samples were then centrifuged at 10,000 x g for 10 minutes, and 100 μl of the resulting supernatant was transferred to a 96-well plate. Mean fluorescence intensity was measured at excitation/emission wavelength of 494/514 or 555/585 nm. To measure the dye drainage into specific LNs, parotid (pLNs), superficial cervical (sCLNs) and deep cervical (dCLNs) lymph nodes were collected 12 hours post-injection. Mean fluorescence intensity in these tissues was measured using the same parameters. For LN ligation experiments, dye was injected 2 days after ligation, and the percentage of dye retention in the eye was measured 6 hours later.

### Surgical ligation of lymph node afferent lymphatics

To further investigate the functional role of specific LNs in ocular and orbital lymphatic drainage, surgical ligation of the afferent lymphatic vessels draining the sCLNs, dCLNs, and pLNs was performed. Mice were anesthetized as described for injections. The rostral neck was then shaved and sterilized. A 2-cm incision was made, and the pLNs, sCLNs and dCLNs were sequentially dissected and exposed using forceps. Depending on the experimental conditions, draining afferent lymphatic vessels were tied off with a 10-0 Nylon sutures and then cauterized or left intact (sham surgery). The lymph nodes themselves were left in place. The incision was closed with 4-0 Vicryl suture, and the mice were then placed on heating pads and continuously monitored until full recovery from anesthesia.

### Flow cytometry for immune profiling

Antibodies used for the experiments included: anti-CD3 (145-2C11, APC, 152306, 1:200), anti-CD4 (RM4-5, PerCP, 100538,1:400; RM4-5, BV605, 100548,1:400), anti-CD8α (53-6.7, BV605, 100744, 1:400; 53-6.7, BV785, 100750,1:400), FOXP3 (FJK-16s, BV711, 1:500), T-bet (4B10, AF488, 1:800), anti-CD44 (IM7, AF700, 103026, 1:200; BV421, 103040, 1:200), anti-CD45 (30-F11, APC-Cy7, 103116, 1:200), anti-TCRβ (H57-597, APC-Cy7, 109220,1:200). Antibodies were purchased from BD Biosciences or BioLegend.

Mononuclear cells were isolated for experimentation and analysis. For lymphocyte analysis, the respective LN was placed in a 60 mm x 15 mm Petri dish containing 2 mL of FACS buffer and mechanically pulverized between two frosted microscope slides. The resulting cell suspensions were passed through a 70-μm filter and centrifuged at 500 x g. The cell pellets were then resuspended in FACS buffer for staining. For tumor-infiltrating lymphocyte analysis, tumors were collected on day 10 after tumor implantation and incubated in a digestion cocktail containing 1 mg/mL collagenase D, 1 mg/mL collagenase A, and 30 µg/mL DNase I in complete RPMI (10% FBS) at 37 °C for 30 minutes, then passed through a 70-μm filter and treated with ACK buffer before resuspension in FACS buffer for staining.

To prevent nonspecific binding, cells were incubated with an Fc receptor-blocking solution (TruStain FcX™, BioLegend, 101320, 1:200) for 10 minutes at 4°C prior to immunostaining. Cells were subsequently stained with corresponding antibodies for 30 min at 4°C, then washed to remove unbound antibodies, and resuspended in FACS buffer. For intracellular staining, BD cytofix cytoperm was used according to manufacturer’s instructions. Flow cytometric analysis was performed using an Attune NxT flow cytometer, and data were analyzed using FlowJo software (Version 10.8.1, Tree Star).

### Tumor model and survival

The YUMMER1.7 mouse melanoma cell line was selected for this study due to its genetic modifications, which closely resemble human melanoma. This model is specifically designed to investigate immune checkpoint inhibition and the underlying mechanisms of anti-tumor responses.^12^ A total of 50,000 YUMMER1.7 tumor cells suspended in 3 µL PBS were injected into the retrobulbar space. In some experiments, the afferent lymphatics of specific LNs were surgically ligated 7 days prior to tumor inoculation, as described above, to direct lymphatic drainage into other designated LNs. Mice were monitored for weight loss and proptosis. The implanted YUMMER1.7 tumor cells were treated with the immune checkpoint inhibitor anti-programmed cell death protein 1 (PD-1) antibody (RMP1-14, Bio X Cell; 200 µg per dose), administered intraperitoneally on days 5, 7, and 9. Isotype control antibody and sham-surgery controls (lymph nodes exposed with afferent lymphatic vessels left intact) were used. Survival was subsequently assessed.

### Statistical analysis

All statistical analyses were performed using GraphPad Prism software. Data were analyzed with a one-way ANOVA with multiple comparisons testing with Prism software. Survival curves were compared using the log-rank (Mantel–Cox) test without adjustment for multiple comparisons. Statistical significance is defined as *P < 0.05, **P < 0.01, ***P < 0.005, and ****P < 0.001. In Figure 5a, ###P < 0.005 denotes the comparison of dCLN ligation with control surgery in anti-PD-1-treated mice.

## RESULTS

### Orbital compartments drain to distinct sets of regional lymph nodes

Evans blue, 40 kDa and 70 kDa dextran each drained to locoregional LNs. Injections into distinct ocular and orbital compartments reproducibly localized to distinct, partially overlapping sets of LNs. Subconjunctival and intracameral injections localized exclusively to the sCLNs. Intravitreal injections localized to both the sCLNs and dCLNs, consistent with our previous findings.^4^ Retrobulbar injections localized to three LN groups: the pLNs, sCLNs, and dCLNs. Eyelid injections localized to the pLNs and sCLNs. Control injections into the flank subcutaneous tissue localized only to the inguinal LNs [Figure 1].

We next assessed the laterality of drainage. Subconjunctival and intracameral injections drained similarly, with detectable dye present only in ipsilateral LNs. Although both retrobulbar and intravitreal injections drained to the dCLNs, retrobulbar injection produced exclusively ipsilateral drainage, whereas intravitreal injections produced bilateral drainage to the sCLNs and dCLNs, suggesting distinct lymphatic pathways to this LN group. Dye accumulated in the pLNs only after retrobulbar and eyelid injections [Figure 1]. Laterality was not assessed for eyelid injections. [Figure 2].

### Individual lymph nodes differentially contribute to compartmental drainage

To determine the functional contribution of individual LNs to drainage from each compartment, we ligated the afferent lymphatics of selected LNs, injected dye into the corresponding compartment, and quantified dye retention. Ligation of all three LN groups markedly increased retention in every compartment. For intracameral and subconjunctival injections, sCLN ligation prolonged dye retention in the eye, whereas ligation of other LNs had no effect. For intravitreal injections, ligation of either the sCLNs or dCLNs partially increased dye retention, consistent with drainage to both LN groups. For retrobulbar and eyelid injections, pLN ligation had the greatest effect on retention, whereas cervical LN ligation had a smaller effect despite dye drainage to these nodes. These findings suggest that LNs differ in their contribution to active drainage to their target sites [Figure 3].

### Orbital draining LNs have distinct T cell profiles

LNs can adopt tolerogenic (suppressive) or inflammatory phenotypes depending on their anatomic location.^13^ To test whether this applied to the orbit, we performed flow cytometry on CD4 T cells from the three LN groups draining the retrobulbar space. The pLNs and sCLNs contained a higher proportion of T helper 1 (Th1) cells (T-bet+ CD4 T cells) than the dCLNs, whereas regulatory T cell (Treg) frequency was enriched in the dCLNs but not in the other two groups [Figure 4].

### Ligation of the deep cervical lymph nodes shifts the anti-tumor immune response

We hypothesized that surgical ligation of specific LNs would shift the immune response in distinct directions. In mice that underwent LN ligation before tumor implantation (n = 10 per group), dCLN ligation enhanced survival following anti-PD-1 treatment, whereas control (sham surgery), pLN, and sCLN ligation all led to earlier endpoints after tumor implantation. Survival after dCLN ligation with anti-PD-1 was also longer than after control surgery with anti-PD-1 (P < 0.005, log-rank test). Among tumor-infiltrating T cells (n = 10 per group), the Th1/Treg ratio was increased only after dCLN ligation and was decreased after pLN ligation [Figure 5].

## DISCUSSION

### Current understanding of orbital lymphatic anatomy

Experiments suggesting the presence of orbital lymphatic channels have been described in various animal studies.^7–9^ In the 1960-70s, Casley-Smith *et al.* and Földi *et al*. demonstrated that cervical lymphatic obstruction in cats and dogs produced marked orbital and ocular edema, implicating a lymphatic pathway in orbital fluid homeostasis.^14–16^ Human data remain limited: Gausas *et al.* histochemically identified discrete lymphatic capillaries in the optic nerve dura and lacrimal gland,^6^ and a single case report described prominent exophthalmos and facial edema following cervical node ligation.^17^ While prior evaluations of healthy adult orbital fat have failed to demonstrate lymphatic vessels, lymphangiogenesis has been reported to occur in inflammatory or infectious states.^18, 19^ Our work advances this literature from static descriptions of channel existence toward a functional map of orbital drainage to specific, immunologically distinct downstream nodes in a murine model.

### Segmented orbital lymphatics allow for unique immune responses

Our data localize orbital draining LNs to the parotid, superficial cervical, and deep cervical LNs in mice and characterize the functional identity of each. The finding that different LNs carry opposing pro-inflammatory and tolerogenic programs reframes orbital LNs as active shapers of immunity, although whether this reflects intrinsic nodal programming or differential antigen delivery remains to be determined. Our findings align with broader recognition, exemplified in the gut, that nodal drainage is compartmentalized and functionally specialized.^13^ Applying this principle to orbital disease, if these specific nodes can be altered, the drainage architecture can be thought of as a therapeutic or surgical target for orbital disease.

### Surgical interruption of lymphatic drainage alters anti-tumor immunity

Surgical and experimental interruption of lymphatic drainage has emerged as an active strategy for reprogramming anti-tumor immunity, providing a mechanistic precedent for analogous manipulation within the orbit. Direct disruption of the tumor-draining lymphatic vessel network, while leaving the draining LN intact, is alone sufficient to accelerate tumor growth and reduce immune cell infiltration in murine melanoma, demonstrating that the vessels themselves, and not only the node, govern the anti-tumor response.^20^ Consistent findings in dermatologic models show that surgical lymphatic damage promotes tumor growth through reduced CD4/CD8 infiltration and impaired adaptive immunity.^21^ At the nodal level, lymphablation with neck dissection or large-field single fraction radiation performed before immune checkpoint inhibition abolished the response to anti–CTLA-4 and anti–PD-1 therapy, leading to significantly worse survival in head and neck squamous cell carcinoma in a murine model.^22^ This principle was similarly demonstrated in mouse colon carcinoma cells, where immune activation induced by checkpoint treatment was observed predominantly in the tumor-draining nodes with local accumulation of CD8^+^ T cells. Surgical resection of these LNs abolished therapy-induced tumor regressions and was associated with decreased immune infiltrate in the tumor microenvironment.^23^ Along the same vein, pharmacologic “ligation” of lymph flow corroborates this principle in preclinical trials across different tumor types. Blocking lymphocyte egress from nodes with the sphingosine-1-phosphate agonist fingolimod (FTY720) has been shown to blunt efficacy of immune checkpoint blockade.^23, 24^

Our data are consistent with this precedent. In the absence of anti-PD-1 immunotherapy, tumor implantation resulted in uniform mortality regardless of which LNs were ligated. With anti-PD-1 therapy, the effect of LN ligation depended on the node: dCLN ligation prolonged survival and increased the Th1/Treg ratio among tumor-infiltrating T cells, whereas pLN or sCLN ligation led to earlier endpoints. This pattern parallels the baseline T cell profiles, in which the dCLNs were Treg-enriched and the pLNs and sCLNs were Th1-enriched, and suggests that the immune consequences of interrupting drainage depend on which node’s drainage is interrupted. Together with the studies above, these preliminary findings raise the possibility that surgically or functionally interrupting lymphatic drainage could shift immune balance in the orbit. As lymphatic-directed strategies are under active investigation in humans outside the orbit,^24^ our findings offer early, hypothesis-generating support for exploring similar approaches in oculoplastic surgery. If further refined and validated, such approaches could inform novel treatment paradigms for orbital inflammatory diseases and malignancies.

### Translational implications

Treatment of non-malignant orbital inflammation, including thyroid eye disease and nonspecific orbital inflammation, remains largely nonspecific.^5^ If particular draining nodes shape the orbital immune response, selectively modulating drainage to those nodes, surgically or pharmacologically, could offer a more targeted alternative to corticosteroids and broad immunosuppression. In orbital malignancy, our results, together with head and neck cancer data in which nodal dissection before checkpoint blockade abolished the response,^22^ suggest that which nodes are preserved or interrupted may influence immunotherapy outcomes. Translation will require mapping human orbital drainage, ideally with noninvasive lymphatic imaging; confirming nodal immune profiles in human tissue and in tumor-bearing hosts; testing the approach in models of orbital inflammation; and determining whether reversible, less invasive modulation of lymphatic flow can reproduce the effect of ligation while avoiding lymphedema.^25^

### Limitations

Several limitations temper these findings. First, murine and human cervical lymphatic anatomy differ substantially: mice have a small, defined set of superficial and cervical LNs, whereas the human head and neck contain multiple hierarchical nodal levels containing approximately 300 LNs in the neck alone; node-specific correlations may not translate directly.^26^ Second, our functional therapeutic data derive entirely from a single tumor line; the extension to other malignancies or even inflammatory and autoimmune orbital disease remains hypothetical and untested here.

Third, our data cannot fully separate intrinsic nodal immune programming from differences in antigen delivery. The Th1-enriched profile of the pLNs and sCLNs and the Treg-enriched profile of the dCLNs were measured at baseline, in LNs from mice without tumors, so they describe the resting composition of each node rather than its response to tumor antigen. Retrobulbar tracing showed that all three LN groups received drainage, but retention studies suggested that they do not contribute equally, with the pLNs accounting for the largest share of active drainage. The survival benefit after dCLN ligation could therefore reflect interruption of drainage to a tolerogenic node, redirection of tumor antigen toward Th1-rich nodes, or both. Likewise, the poorer outcomes after pLN or sCLN ligation could reflect loss of drainage to a pro-inflammatory node or loss of the principal site of antigen delivery. Ligation could also alter delivery of the anti-PD-1 antibody itself to the tumor and regional nodes, which the sham surgery control would not account for. Distinguishing these explanations will require tracking tumor-derived antigen directly, for example with fluorescent or ovalbumin-expressing tumor cells and antigen-specific T cell readouts, and profiling LN T cell populations in tumor-bearing mice.

Fourth, LN disruption does not exist in a vacuum, and in this study, it was evaluated primarily as a single intervention. Cervical lymphadenectomy and afferent-vessel disruption can contribute to secondary lymphedema, sustained interstitial fluid overload, and downstream inflammatory and fibrotic tissue changes,^25^ any of which could confound the immune readouts we attribute specifically to interruption of drainage to a defined node. Additionally, this study looked at a point-in-time assessment and did not assess long-term lymphatic remodeling or functional recovery that could theoretically lead to immune relocation to alternative lymphoid sites. Although debated, immune re-mapping in a clinical context has only been described in a murine model in one non-peer reviewed pre-print study.^27^

Finally, we did not assess the effects of LN disruption with radiation or other systemic chemotherapies or immunotherapies, often common in treatment of head and neck malignancies and are themselves implicated in lymphedema.^25^

Nevertheless, despite these limitations, our study advances the understanding of orbital immunology and establishes a framework for future investigation, including in human tissue.

### Conclusions

This study defines the LNs that drain the murine orbit and shows that they differ in their immune profiles. In a murine tumor model, interrupting drainage to different nodes was associated with divergent responses to checkpoint blockade, providing a rationale for testing node-directed immune modulation as a therapeutic strategy in orbital inflammatory and neoplastic disease once human orbital drainage has been mapped.

